# CoMMpass Explorer enables multiple myeloma patient cohort comparison using integrated clinical, genomic, and gene expression resources

**DOI:** 10.64898/2026.12.17.774253

**Authors:** Wanxing Zhang, Steven M. Foltz, Rita Mormando, Jonathan Rodiger, Jessica Schulman, Ali S. Ropri, Arianna Haynes, Yuxin Jin, William C. Pilcher, MMRF Immune Atlas Network, David Avigan, Ioannis Vlachos, Manoj Bhasin, Sacha Gnjatic, Ravi Vij, Li Ding, Shaji Kumar, John Carpten, Jonathan Keats, Sagar Lonial, Alexander M. Gout, Katie Wozniak, Hearn J. Cho, George Mulligan, Chaitanya Acharya

## Abstract

Multiple myeloma (MM) is an adult blood cancer with a five-year overall survival rate of 63.7%. The Multiple Myeloma Research Foundation’s CoMMpass study followed 1143 patients over 8 years, characterizing the clinical, genomic, and transcriptomic landscape of MM. CoMMpass Explorer (CE) is an interactive research tool empowering broad analysis of CoMMpass data, including recently developed scRNA of the tumor microenvironment. CE compares user-defined cohorts based on clinical, genomic, bulk gene expression, and scRNA data, enabling multivariable survival analysis, mutational profiling, pathway enrichment, and cell type analysis. We used CE to reproduce previous CoMMpass publications, including the prognostic significance of WEE1 overexpression, an Editor/Inflammation high-risk classifier, and the immune microenvironment differences observed in rapid progressors versus non-progressors. We then explored new findings related to Consensus Genomic Staging risk, leveraging CE’s integrated bulk and single-cell data types to identify genes and pathways overexpressed in high-risk patients.

**Statement of Significance:** MMRF CoMMpass Explorer (CE) enables multi-modal characterization of multiple myeloma by integrating clinical, genomic, gene expression, and single cell immune microenvironment data. CE empowers hypothesis-driven research, study replication, and discovery of molecular and cellular features associated with outcome. CE’s user-friendly interface delivers pre-built, hands-on cohort comparison analyses to all researchers.

## Introduction

Multiple myeloma (MM) is an adult blood cancer with an expected 36,000 new diagnoses in the United States in 2026, representing 1.7% of all new cancer diagnoses (NCI SEER Database). The five-year overall survival rate for patients diagnosed between 2016-2022 was 63.7%. While the latest generation of therapies continue to improve patient outcomes, curative treatment strategies remain uncertain. Well-documented recurrent genomic events including mutations, copy number alterations, and translocations, as well as clinical and demographic factors contribute to individual patient disease risk profiles.^1^ Several studies now show the importance of both genomic and immune contributions to disease initiation and progression.^2,3^

The Multiple Myeloma Research Foundation’s CoMMpass study followed 1143 patients from 2011 to 2023 while measuring a variety of clinical and genomic variables (NCT01454297). Patients were characterized at baseline and other clinical timepoints using whole genome sequencing (WGS), whole exome sequencing (WES), and bulk RNA-seq of bone marrow aspirate samples enriched for tumor plasma cells (CD138+ cell sorting). Somatic mutations, fusions, structural variants, copy number alterations, and gene expression were measured to describe the genomic landscape of MM.^4,5^ More recently, the MMRF Immune Atlas consortium analyzed single cell RNA-seq (scRNA) of the bone marrow microenvironment (BMME, CD138- cell sorting) from a subset of CoMMpass patients, demonstrating the utility of immune profiling in MM (see myelomaimmuneatlas.themmrf.org).^6^

Interim versions of CoMMpass data have been shared publicly since 2014 and are the cornerstone of numerous discoveries on MM heterogeneity, risk, outcomes in racial groups, new drug development targets, and the recent IMS/IMWG Consensus Genomic Staging (CGS) risk stratification system for MM.^7^ As of late 2026, there are over 700 published journal articles using CoMMpass data in PubMed Central. The CoMMpass study has now completed collection of biological samples and patient clinical outcome data. We integrated the final clinical and genomic data (Interim Analysis 24, IA24) of CoMMpass to enable exploration of this unique and large myeloma data ecosystem. CoMMpass Explorer (CE) is a web-based application providing a user-friendly environment for cohort comparison and visualization of clinical, genomic, and transcriptomic data derived solely from CoMMpass (see themmrf.org/commpass-explorer). Access to MMRF CoMMpass data is only available through MMRF Virtual Lab^®^ (see virtuallab.themmrf.org) and not through CE.

## Results

### Cohort Builder defines cohorts for comparison

CE is a web-based interactive application enabling users to define custom patient cohorts and perform real-time analyses across clinical, genomic, and transcriptomic data (Figure 1). CE utilizes preprocessed data files and is built using R Shiny.^8,9^

**Figure 1:**
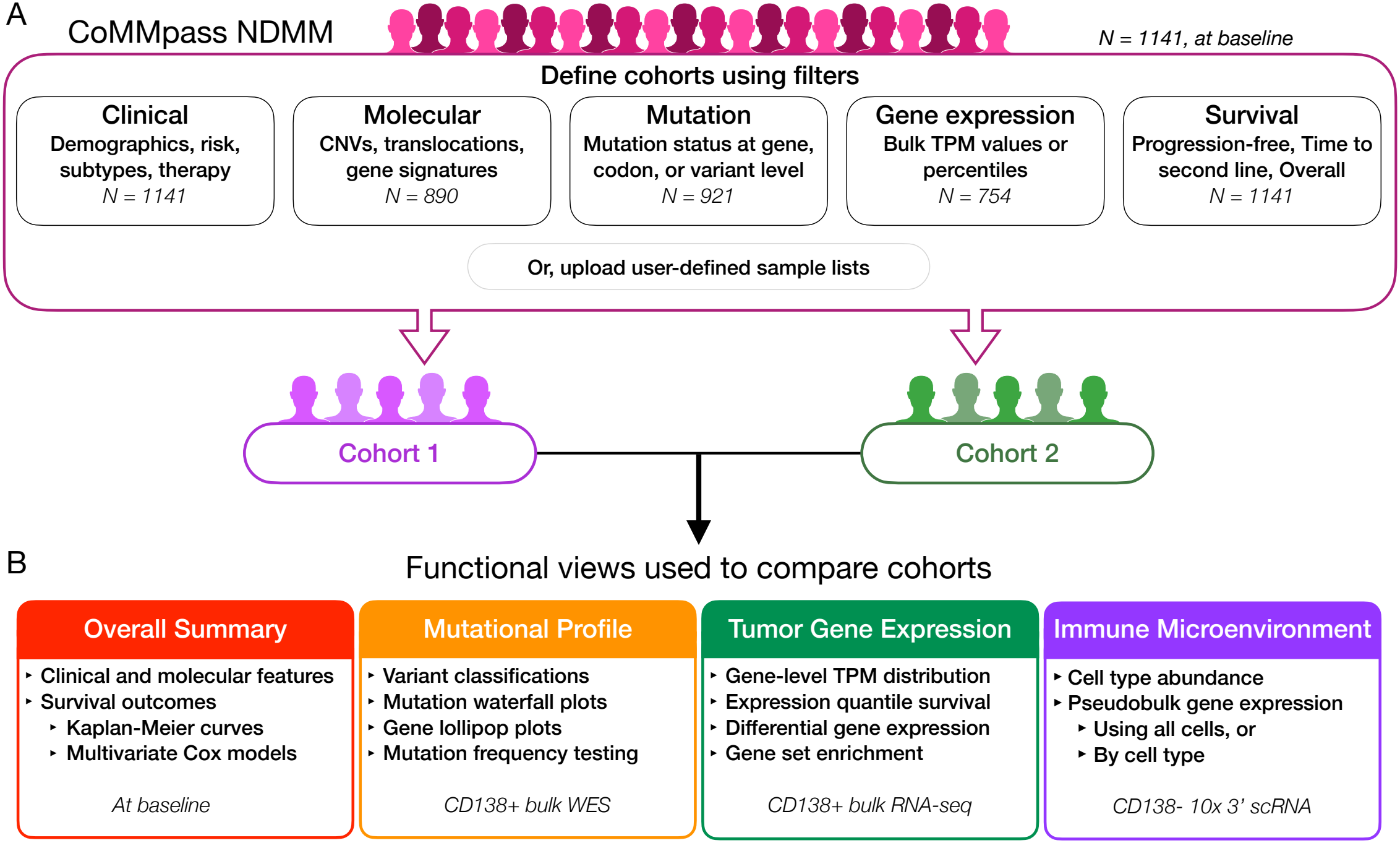
CoMMpass Explorer app overview. **A**. Users define two cohorts for comparison using filters based on clinical, molecular, mutation, gene expression, and survival data. Users may also upload their own sample lists to define cohorts. **B**. CoMMpass Explorer presents four functional views, including an Overall Summary, Mutational Profile, Tumor Gene Expression, and Immune Microenvironment. Each view includes several tools and visualizations for cohort comparison.

A central feature of CE is the cohort builder (Figure 1A). Users define cohorts based on clinical attributes (e.g., risk group, therapy received), molecular features (copy number, translocations), mutations, gene expression, and survival outcomes. The platform provides four functional views to compare cohorts corresponding to available data types. Users may also upload a list of CoMMpass patient identifiers to define cohorts based on external selection. Users may also provide cohort names to be used in downstream visualizations.

### Functional views test and visualize cohort differences

#### Overall Summary

The Overall Summary presents high-level clinical summaries for the two user-defined cohorts (Figure 1B). Demographic and clinical feature distributions (such as age, sex, risk, laboratory values, cytogenetic abnormalities, etc.) are shown side-by-side for Cohorts 1 and 2. CE automatically generates plots (bar charts, histograms) for each selected feature to visualize differences. A univariate comparison table highlights significant differences in clinical variables between the cohorts (for categorical features, Fisher’s exact test or chi-squared test; for continuous variables, t-test or nonparametric tests as appropriate). Kaplan-Meier curves showing progression-free survival (PFS), overall survival (OS), and time to second line therapy, are plotted for each cohort. Multivariable Cox proportional hazards (Cox PH) models allow users to select which covariates (e.g., clinical features, gene expression levels) to include and choose the survival endpoint. Hazard ratios with confidence intervals and p-values for each covariate are displayed in a forest plot.

#### Mutational Profile

The Mutational Profile view enables exploration of somatic mutation landscapes using WES-derived somatic mutations (Figure 1B). CE includes maftools visualizations to summarize and compare mutation profiles.^10^ An oncoplot displays the top mutated genes and mutation frequencies, with each column representing a patient sample and each row a gene. A lollipop plot shows the positions of mutations along the protein, highlighting hotspots. Interaction plots examine the co-occurrence or mutual exclusivity of mutations for a gene pair. CE also tests for differences in mutation frequency between Cohorts 1 and 2 using Fisher’s exact test.

#### Tumor Gene Expression

The Tumor Gene Expression Profile view uses RNA-seq gene expression from CD138+ sorted bulk tumor plasma cells (Figure 1B) to compare cohorts at the gene and pathway level. Users can query any gene using HUGO symbols to visualize its expression distribution in each cohort. The app displays density curves and box plots for Cohorts 1 and 2 (TPM or log-scale) as well as a statistical test (Wilcoxon rank-sum) to quantify differences (TPM). Users may split cohorts by gene expression median or quartiles to perform and plot Kaplan-Meier survival curves for high versus low expression in each cohort. On-demand differential expression analysis (DESeq2) identifies broader transcriptional differences between cohorts.^11^ This returns a table of genes with log2 fold changes and adjusted p-values and a volcano plot highlighting the top differentially expressed genes. Gene set enrichment analysis based on precomputed ssGSEA enrichment scores identifies differentially regulated pathways.

#### Immune Microenvironment

The Immune Microenvironment view enables exploration of the BMME immune cell composition and gene expression, using CD138- sorted single-cell RNA-seq data from the MMRF Immune Atlas and pseudobulked expression on a per patient and cell type level (Figure 1B).^6^ Cell type abundances showing the proportion of each cell type (of total cells sequenced) are calculated for each patient with differences visualized by side-by-side box plots for each cell type (Wilcoxon rank-sum test). For each cell type, CE also compares the cell cycle distribution between cohorts using the percentage of cells in G0/G1, S, or G2/M phase.

Differences indicate altered proliferation rates of specific immune subsets. In the Pseudobulk Expression analysis, users select a specific cell type (e.g., CD8+ T cells or monocytes or plasma cells) and examine the gene expression profiles aggregated from single cells of that type. As in the Tumor Gene Expression view, CE uses cell-type specific pseudobulk to compare gene expression distributions, quantile survival, and differential expression between Cohorts 1 and 2.

### Reproduction of CoMMpass studies

To demonstrate CE’s utility, we investigated key findings from previously published CoMMpass analyses.

#### WEE1 expression associated with poor PFS

Using data from CoMMpass IA19, Simhal et al. reported that high expression of the cell-cycle regulator WEE1 is associated with significantly worse PFS in multiple myeloma, independent of other prognostic factors and therapy.^12^ Using CE, we stratified patients into WEE1-high (top third) and WEE1-low (bottom third) groups (Figure 2A). CE’s Kaplan-Meier curves show inferior PFS in the WEE1-high group (p < 0.0001, log-rank test) (Figure 2B). In CE’s multivariable Cox PH model, WEE1-high status remained an independent prognostic factor (WEE1-high HR = 1.88, 95% CI 1.39-2.55; p < 0.001) after adjusting for APOBEC, chromothripsis, t(4;14), TP53 functional copies, 1q21 gain, hyperdiploidy, MAF translocation, and t(11;14) (Figure 2C). WEE1 status remained a significant univariate predictor of PFS when patients were stratified by autologous stem cell transplant (ASCT) or triplet therapy (IMiD and/or chemotherapy, proteasome inhibitor, steroid) status (ASCT with or without Triplet, Triplet with or without ASCT, and ASCT with Triplet) (Figure S1A-C).

**Figure 2:**
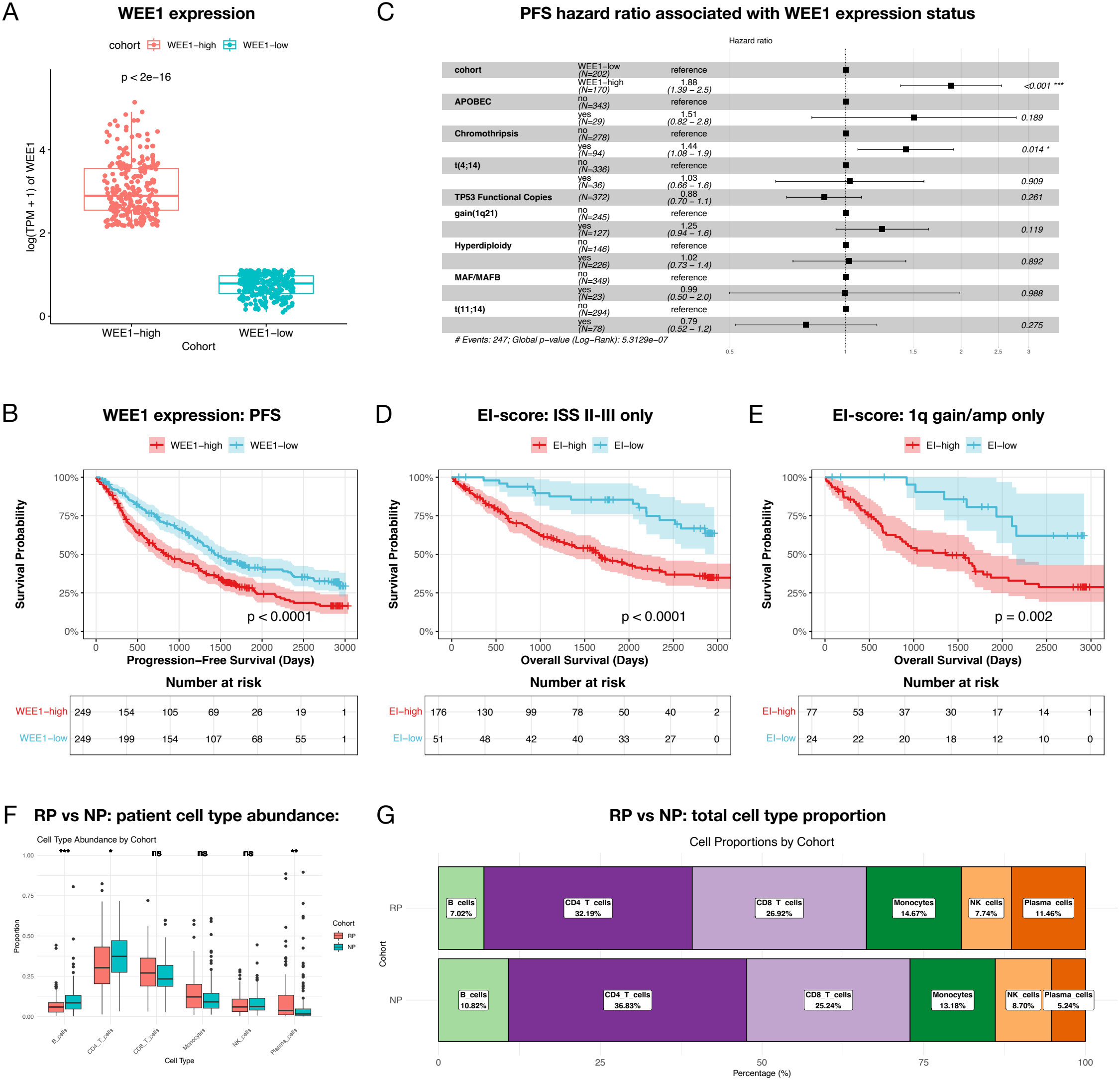
Reproduction of CoMMpass studies. **A**. WEE1 expression defines WEE1-high (top third) and WEE1-low (bottom third) cohorts. **B**. Progression-free survival (PFS) Kaplan-Meier (KM) curves comparing WEE1-high and WEE1-low groups. **C**. Forest plot showing PFS hazard ratios for each variable in a Cox proportional hazards model, including WEE1-high and WEE1-low categories. **D**. Overall survival (OS) KM curves comparing Editor/Inflammation score cohorts EI-high and EI-low, limited to ISS II-III patients. **E**. OS KM curves comparing EI-high and EI-low cohorts, limited to 1q gain or amplification patients. **F**. Box plot comparison of each patient’s cell type abundances, split by Rapid progressors (RP) and Non-progressors (NP). **G**. Overall cell type proportions of RP and NP cohorts.

#### Editor/Inflammation high-risk classifier

Grasedieck, et al. used CoMMpass IA14 to describe an APOBEC/inflammation-based score (Editor/Inflammation; EI-score) that stratified existing patient risk scoring schemes like ISS, R-ISS, and R2-ISS.^13^ We computed EI-scores outside of CE and uploaded patient identifiers to create two cohorts: EI-high (EI-score >= 9, n = 185) and EI-low (EI-score <= 3, n = 126). CE showed that EI-score stratifies OS within ISS stage II/III patients (Figure 2D) and within adverse cytogenetic subsets such as 1q gain/amplification (Figure 2E). Extending to current risk definitions, CE found EI-score to be an independent predictor of poor OS after controlling for CGS risk (EI-high HR = 3.54, 95% CI 2.19-5.71; p-value = 2.24×10^-7^). Using CE, we also examined distributions of the five gene expression components of EI-score[OS]: APOBEC2, APOBEC3B, IL11, TGFB1, and TGFB3 (Figure S1D).

#### Immune cell abundances in rapid progressors versus non-progressors

The MMRF Immune Atlas profiled a CoMMpass subset using single-cell RNA-seq from CD138-negative sorted bone marrow aspirates to characterize cells present in the BMME. In line with Pilcher et al.’s analysis using CoMMpass IA22, we used CE to define a cohort of Rapid Progressors (RP) as those patients experiencing a progression event within 18 months (event and not censored within 548 days, n = 286) and a cohort of Non-Progressors (NP) as those patients with PFS greater than 4 years (event or censored after 1460 days, n = 414) (Figure S1E).^6^ Rapid progressors (n = 100 with scRNA) collectively showed lower levels of CD4+ T cells (32.2% RP vs. 36.8% NP) and B cells (7.0% vs. 10.8%) with higher levels of plasma cells (11.5% vs. 5.2%) compared to NP (n = 132 with scRNA) (Figure 2F-G).

These examples demonstrate CE’s ability to perform key analyses using preprocessed clinical, tumor, and TME data. Notably, CE is populated with the final genomic and clinical data for CoMMpass, which is one to five years more mature than these prior reports, highlighting the robustness of CE and CoMMpass data overall.

### New findings using Consensus Genomic Staging (CGS)

Consensus Genomic Staging (CGS) is a recent consensus international expert classifier that uses genomic and cytogenetic features to describe patients as high risk (HR) or standard risk (SR).^7^ In CoMMpass, 249 patients met one or more CGS criteria for HR, while 573 patients were classified as SR (see Methods). Using CE, we compared the clinical outcomes and molecular profiles of HR and SR patients.

*Clinical outcomes and features* As expected, the HR cohort showed significantly worse PFS (HR median PFS ~800 days, SR ~1500 days; p < 0.0001, log-rank test) (Figure 3A). Consistent with the definition of CGS and well-established myeloma biology, the HR cohort was significantly enriched for genomic features including del(17p), 1q21 gain/amplification, t(4;14), MAF/MAFB alterations, and also exhibited higher baseline β2-microglobulin (all p < 0.001). Beyond these risk-defining lesions, the cohorts also show differences in mutational processes, including chromothripsis and APOBEC signature more common in HR and hyperdiploidy more common in SR (all p < 0.001). Collectively, these results highlight expected differences between CGS HR and SR groups.

**Figure 3:**
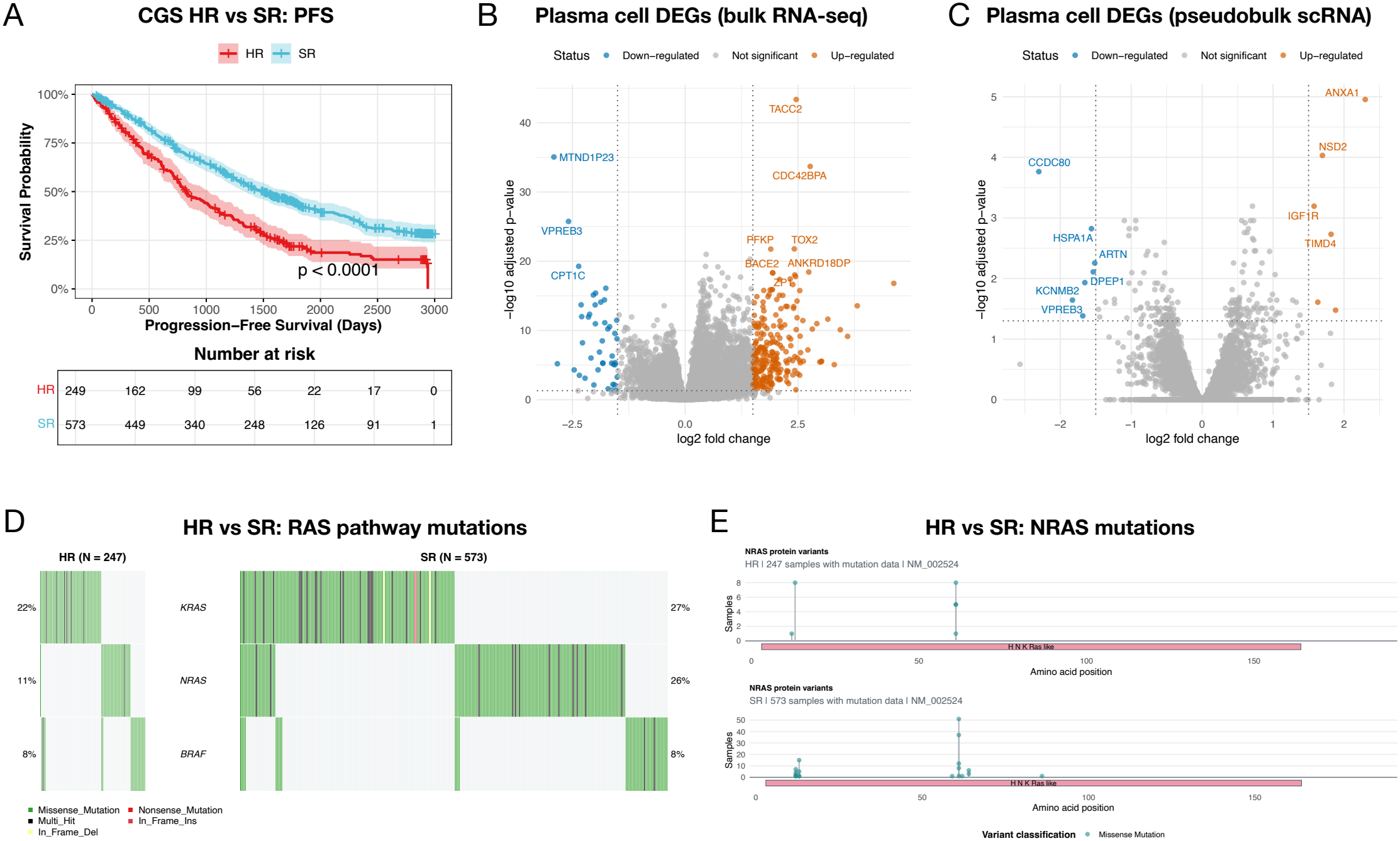
New findings using Consensus Genomic Staging (CGS). **A**. Progression-free survival Kaplan-Meier curves comparing High Risk (HR) and Standard Risk (SR) groups defined by IMS/IMWG Consensus Genomic Staging (CGS). **B**. Differentially expressed genes (DEGs) measured using bone marrow CD138+ tumor plasma cells, up-regulated in HR or down-regulated in HR. **C**. DEGs from pseudobulked bone marrow plasma cells, up-regulated in HR or down-regulated in HR. **D**. RAS pathway (including KRAS, NRAS, and BRAF) mutations in HR and SR patients. **E**. Lollipop plots comparing the location and frequency of NRAS mutations in HR and SR patients. Mutation hotspots are at G12/G13 and Q61.

#### Bulk tumor transcriptome

We next explored whether HR patients exhibit distinctive gene expression patterns. CE identified a set of differentially expressed genes (DESeq2, FDR-adjusted p < 0.05) (Figure 3B). HR tumors showed strong upregulation of growth-factor and oncogenic programs, including CD8B2, SFRP2, BACE2, FGFR3, PFKP, CDC42BPA, and CD70. MAF was also upregulated in HR, consistent with biology captured by HR classification. Gene set analysis via ssGSEA showed HR tumors to be significantly enriched for several pathways, including angiogenesis, chromosomal instability, E2F targets, ECM, estrogen response early and late, G2M checkpoint, invasiveness, mTORC1 signaling, MYC targets, and PI3K-AKT-mTOR signaling, whereas Notch signaling and nucleotide excision repair pathways were enriched in SR (Figure S1F). Overall, these bulk transcriptomic patterns suggest that CGS HR myeloma is characterized by increased proliferative and growth-factor signaling with stromal/angiogenic and chromosomal-instability programs, consistent with its clinically aggressive and treatment-resistant phenotype.

#### Single-cell transcriptome

Finally, we leveraged scRNA in CE to see if the immune context differed between HR and SR patients. Immune cell types, such as T cells, NK cells, and monocytes, did not show significant proportion differences between HR and SR in this baseline snapshot, although there was a slight trend toward fewer monocytes in HR patients (SR: 15.29% of cells versus HR: 11.91%). However, within the malignant plasma cell compartment, we observed higher expression in HR patients of genes previously linked to HR biology, including NSD2, MAF, IGF1R, and ANXA1 (Figure 3C). NSD2 and ANXA1 levels remained significantly associated with worse PFS (hazard ratio > 1, p < 0.001) after controlling for CGS risk, age, and sex, indicating that tumor expression of these genes captures prognostic value not fully explained by the CGS classification. Beyond plasma cells, we did not identify any robust differential expression signals across other immune cell types between CGS HR and SR patients in pseudobulk comparisons. These analyses illustrate that CE can nominate risk-associated transcriptional programs while providing an integrated framework to test whether observed signals remain prognostically informative in multivariable survival models.

#### RAS pathway mutation analysis

CE can be used to investigate mutational subgroups to inform the relevance of targeted therapies in MM, including the ongoing interest in disrupting RAS function, which is frequently activated. At diagnosis, KRAS (26.0%, n = 239 patients out of 921 at baseline), NRAS (21.5%, n = 198), and BRAF (7.8%, n = 72) are among the most frequently mutated genes, and pathway activation increases in relapsed disease in MM.^1,14^ The proportion of HR and SR patients with KRAS and BRAF mutations is similar to the overall MM population (Figure 3D).

However, there are significantly fewer patients with NRAS mutations in the HR group (10.9%, n = 27 out of 247) compared to the SR group (25.7%, n = 147 out of 573) (p-value = 1.0×10^-6^, Fisher’s exact test), mirroring previous observations of NRAS mutation depletion in t(4;14) and 1q groups.^5,15^

The biological difference between different NRAS mutations remains poorly understood. The reduced frequency of NRAS mutant cases in HR prompted us to investigate if this was associated with a specific difference in which codons are mutated. Other MM datasets using targeted sequencing have reported fewer NRAS Q61 mutations in t(4;14). ^16^ We did not observe such depletion across the broader CGS HR category as a whole (70.4%, n = 19 out of 27) compared to SR (71.4%, n = 105 out of 147), despite an apparent visual difference in their distribution caused by a dominant G13R mutation (n = 8) in HR and a variety of lower frequency G12 and G13 events in SR (Figure 3E).

## Discussion

Multiple myeloma is a plasma cell blood cancer with durable disease control being the most significant unmet clinical need. Large data resources like the MMRF CoMMpass study (NCT01454297) that include clinical outcomes are critical for the discovery, validation, and reproduction of scientific findings that have contributed to translational and clinical research and have improved treatment options for patients. CE facilitates access to the vast multi-omic data generated by CoMMpass, along with clinical outcomes associated with diverse therapeutic regimens, including combinations of immunomodulatory agents, proteasome inhibitors, corticosteroids, chemotherapeutic agents, and autologous stem cell transplantation. Investigators can leverage CE’s interactive platform to query clinical and genomic relationships in a unified framework, alleviating the need for downloading raw and processed data files. This lowers the barrier to entry for all researchers to explore important questions in multiple myeloma. By enabling dynamic cohort comparisons, CE encourages users to explore patient heterogeneity in myeloma, characterize molecularly defined subgroups, and identify patients who may benefit from certain types of therapy. For example, stratification by genetic lesion or gene expression may reveal associations with survival or other molecular features.

Reproducing published findings demonstrates CE’s data and analytic integrity and illustrates how CE can be used as a reference tool to quickly test results from other papers. In this way, CE can help contextualize new findings against the backdrop of a large, well-annotated cohort. CE currently focuses on baseline (diagnosis) data from CoMMpass. While it includes survival outcomes that are observed longitudinally, the platform does not yet allow tracking changes within individual patients throughout their disease course. Furthermore, CoMMpass predominantly reflects the therapeutic landscape of myeloma that preceded frontline quadruplet regimens and newer immunotherapies. Future development includes incorporating additional single cell gene expression data, bulk methylation, mutation frequency and clonality, and additional clinical laboratory measures. Statistical tests are generally univariate and exploratory with nominal p-values reported except as noted, helping to identify signals meriting further investigation. Despite these limitations, the strength of CE lies in its breadth, interactivity, and integration of quality-controlled multi-omic and clinical data, allowing users to focus on analysis rather than data wrangling.

## Methods

### Clinical Data (n = 1141 patients)

We aggregated comprehensive clinical information for all newly diagnosed multiple myeloma patients in the CoMMpass study (NCT01454297) with data annotated at baseline. This includes demographics, baseline lab values (e.g., serum beta-2-microglobulin, LDH, creatinine), first-line treatment information, survival outcomes, and established risk features such as Consensus Genomic Staging (CGS).^7^ We also integrated molecular risk markers, including recurrent copy number events (1p deletion, 1q21 gain, 13q deletion, 17p deletion), translocations (e.g., t(4;14), t(11;14), t(14;16)).^5^ Additionally, each patient’s genetic ancestry was inferred **(see Genetic Ancestry methods)**. All clinical and outcome data - progression-free survival (PFS), overall survival (OS), time to second line therapy - were obtained from the latest CoMMpass data release (IA24 release) and updated for accuracy.

### Somatic Mutation Data (WES, n = 921 patients)

We compiled whole-exome sequencing (WES) mutation calls for 921 CoMMpass patients from their baseline tumor samples. The somatic variants were curated into a unified Mutation Annotation Format (MAF) file using maftools, standardizing gene names and annotations for input into downstream analysis and visualizations.^10^ Mutations were called using the overlap of three or more tools, including Strelka2,^17^ and MuTect2,^18^, Octopus,^19^ VarDict,^20^ and Lancet.^21^

### Bulk Tumor RNA-seq (n = 754 patients)

We obtained bulk RNA sequencing data from CoMMpass, consisting of gene-level expression counts for 754 baseline tumor samples (CD138+ plasma cells). Raw read counts from Salmon quantification were normalized to transcripts-per-million (TPM) after removing IG genes to facilitate cross-patient comparisons of gene expression distributions.^22^ For analyses requiring differential expression between cohorts, we used DESeq2 for count-based modeling.^11^ Within CE, users can select any gene to compare its expression (TPM) distribution across cohorts (visualized with density plots and overlaid histograms) and perform Wilcoxon rank-sum test for expression differences. We precomputed single-sample gene set enrichment scores (ssGSEA) for each tumor RNA-seq sample using MSigDB gene sets, enabling rapid statistical comparison of pathway activity (e.g., cell cycle, angiogenesis) between cohorts.^23–25^

### Single-Cell RNA-seq (Immune Microenvironment, n = 335 patients)

To characterize the bone marrow immune microenvironment, we incorporated data from the MMRF Immune Atlas project.^6^ Bone marrow mononuclear cells from 335 CoMMpass patients were profiled by 3’ single-cell RNA sequencing, yielding a dataset of >1 million cells spanning major immune populations. Each cell was annotated with a cell type (T cells, B cells, monocytes, NK cells, plasma cells, etc.) and cell cycle phase. For integration into CE, we generated pseudobulk expression profiles for each patient by cell type, allowing cohort-level comparisons of gene expression within specific cell subsets. We also calculated the proportion of each cell type per sample and the distribution of cells across cell cycle stages.

### Genetic ancestry (n = 855 patients)

We performed global ancestry analysis using germline variants from peripheral blood WES. Reference genotypes from 1000 Genomes included AFR, AMR, EUR, and EAS populations. Global ancestry proportions were inferred using PLINK for principal components analysis and ADMIXTURE v1.3.0 (K=4, –cv=10).^26–28^ Patients with >= 50% AFR genetic similarity were categorized as AFR High, and patients with AFR genetic similarity < 50% were categorized as AFR Low, showing over 99% concordance with self-reported ancestry.

### Consensus Genomic Staging (CGS) risk classification (n = 822 patients)

The IMS/IMWG 2025 Consensus Genomic Staging (CGS risk) defines four criteria for assessing individual patient risk of experiencing poor outcome.^7^ Criterion 1: del(17p), with a cutoff of > 20% clonal fraction, and/or TP53 mutation. Criterion 2: an IgH translocation including t(4;14), t(14;16), or t(14;20) co-occurring with 1q+ and/or del(1p32). Criterion 3: monoallelic del(1p32) with 1q+, or biallelic del(1p32). Criterion 4: beta-2 microglobulin ≥ 5.5 mg/L with normal creatinine (< 1.2 mg/dL, or < 106.082 micro-mol/L). Meeting one or more criteria classifies a patient as high risk. Copy number was derived from whole-genome sequencing data using copy number segments reported by GATK.^29^ For segments overlapping specific genomic regions of interest (e.g., 1p32), we calculated copy number using the length-weighted average of the segment means. The cutoff for bi-allelic loss was < log2(0.4) = −1.3219. The cutoff for single copy loss with > 20% clonal fraction was < log2(1.8/2) = −0.152. The cutoff used for single copy gain with > 20% clonal fraction was >= log2(2.2/2) = 0.1375.

## Code Availability

Code for the MMRF CoMMpass Explorer web app is available at https://github.com/theMMRF/MMRF_CoMMpass_Explorer.

## Data Availability

Users may apply for access to MMRF CoMMpass Explorer at themmrf.org/commpass-explorer. Users may then access the app at commpassexplorer.themmrf.org. CoMMpass data may only be accessed through the MMRF Virtual Lab^®^ (virtuallab.themmrf.org).

## Acknowledgments

We thank the patients, caregivers, and health care providers who participated in the CoMMpass longitudinal observational study (NCT01454297). We acknowledge all MMRF team members who have contributed to making this resource available to the research community.

## Figure Legends

**Figure S1:**
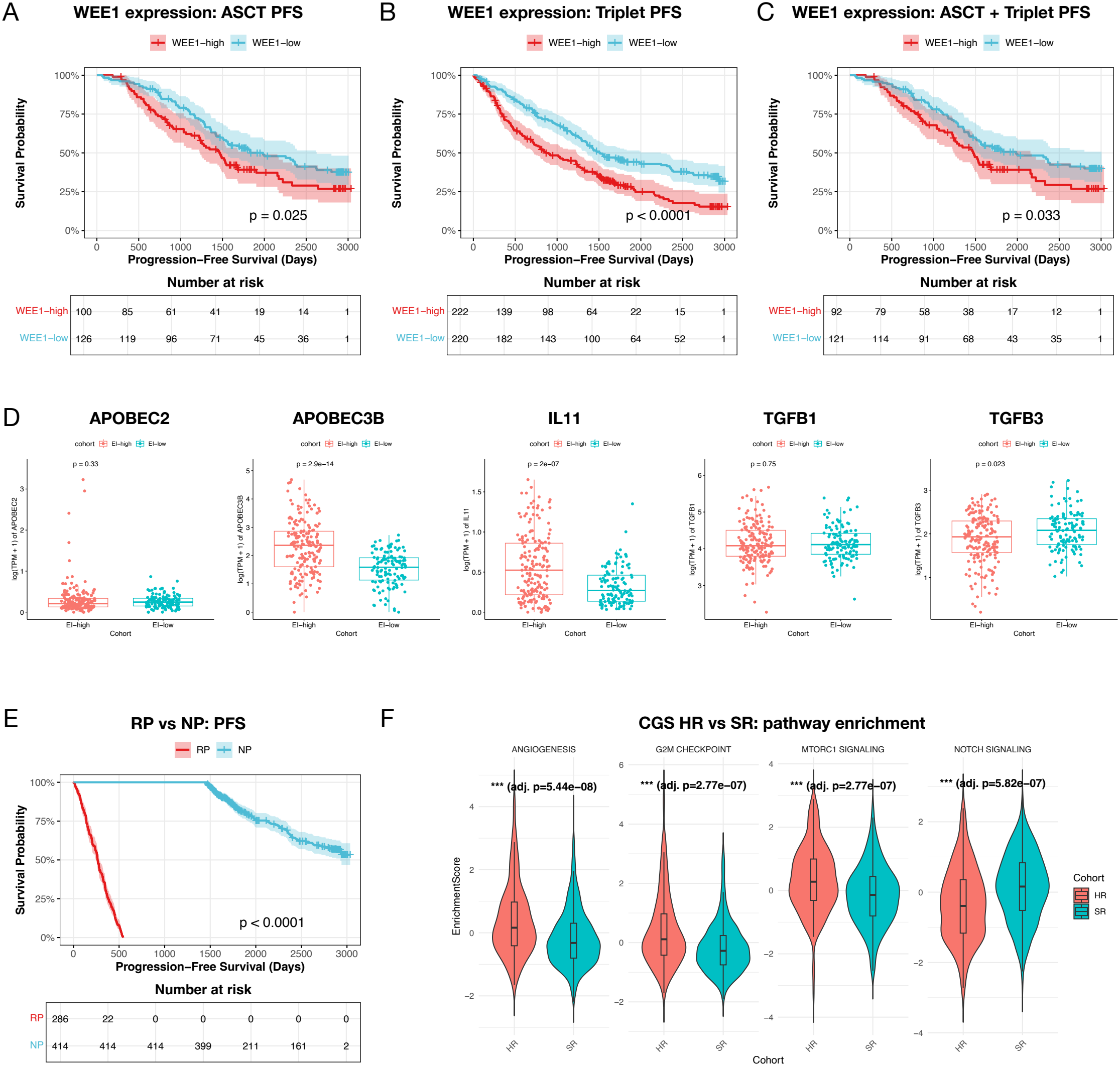
**A-C.** Progression-free survival (PFS) Kaplan-Meier (KM) curves comparing WEE1-high and WEE1-low cohorts stratified by treatment groups (**A**. ASCT (with or without Triplet), **B**. Triplet (with or without ASCT), or **C**. ASCT with Triplet). ASCT: autologous stem cell transplant. Triplet: treatment with IMiD and/or chemotherapy, plus proteasome inhibitor and steroid. **D**. Gene expression levels of genes contributing to the Editor/Inflammation score OS model, split by EI-high and EI-low cohorts. **E**. PFS KM curves comparing Rapid Progressors (RP) and Non-progressors (NP). RP cohort must have an event (no censoring) before 548 days (18 months). NP cohort must have no event or censoring before 1460 days (4 years). **F**. Single sample gene set enrichment analysis (ssGSEA) comparing gene sets between IMS/IMWG Consensus Genomic Staging (CGS) High Risk (HR) and Standard Risk (SR) cohorts.

